# MULTISCALE KINETIC MODELLING OF TUMOUR–IMMUNE BISTABILITY MEDIATED BY SUBCELLULAR MESSENGERS

**DOI:** 10.64898/2026.12.25.776772

**Authors:** Juan Calvo, Rene Fabregas, Juan Soler, Elena Torres

**Affiliations:** Universidad de Granada

**Keywords:** Kinetic theory of active particles, multiscale modelling, messengers, tumour–immune competition, TGF-*β*, bistability, saddle-node bifurcation

## Abstract

Active particles can influence one another through messengers that they produce and to which they respond. Within the kinetic theory of active particles, we couple the activity distributions of the populations to balance equations for the concentrations of these messengers. We study how this coupling affects tumour–immune competition when transforming growth factor beta (TGF-*β*) favours tumour growth and suppresses the immune response.

A formal monokinetic closure gives a system of three ordinary differential equations for tumour cells, activated T cells and TGF-*β*. We prove global existence, nonnegativity and ultimate boundedness for the reduced system. With the other parameters fixed at their baseline values, two saddle-node bifurcations delimit an interval of messenger clearance rates in which two locally asymptotically stable positive equilibria coexist with a saddle. The stable equilibria correspond to control at low tumour burden and to tumour escape. With the same cellular parameters, the messenger-free system has a unique positive equilibrium, which attracts all solutions with positive initial tumour density. We relate this change in the equilibrium diagram to the constitutive interaction laws and examine the dependence of the outcome on the initial populations.

## 1. Introduction

The kinetic theory of active particles (KTAP) has progressively developed into a general mathematical framework for modelling large systems of interacting living or adaptive entities [6, 7]. A distinctive feature of this approach is the way in which one passes from individual behaviour to collective evolution. One starts by identifying the internal state of an individual, described by a variable called the *activity*, and the mechanisms by which individuals influence one another. The evolution equation for the distribution of activities is then obtained by balancing the gains and losses due to these interactions.

An encounter may change the state of either individual, give rise to new individuals or lead to the disappearance of one of them. Even within the same population, individuals may respond quite differently to a given stimulus. Consequently, two populations of the same size may have quite different effects on their surroundings. The choice of the activity variable and of the interaction laws is central to the modelling of this heterogeneity.

This strategy has proved fruitful in the study of biological systems [1, 12, 19], social and behavioural dynamics [2, 13], evolutionary economics [8, 18], collective motion [3, 10, 11] and, more recently, collective decision processes in scientific machine learning [9].

In many of these applications a further question arises. How does one describe the action of an individual on others with which it may never come into direct contact? A cell, for instance, may secrete a cytokine that influences other cells for as long as it remains in the medium. In a social system, information collected from a population may be disseminated selectively and influence subsequent decisions. In both examples, the active particles contribute to the production of a signal and respond to the signal that reaches them.

We shall refer to the entities carrying this signal as *messengers*. Their production, persistence and eventual disappearance are part of the dynamics of the system. In the cellular example, even complete knowledge of the present cell populations need not determine the concentration of the cytokine. One also needs to know how much has been secreted in the past and how rapidly it has been removed.

Related questions arise in recent multiscale developments of KTAP. Burini and Knopoff [14, 15] have studied molecular messengers in viral–immune competition and proposed a general kinetic description of interactions across scales. Burini, Knopoff and Serrano [16] have developed a related model for the immune response in coeliac disease. We consider a spatially homogeneous setting in which the active populations retain their activity distributions, while each messenger population is represented by its total concentration. A single messenger may be produced by several populations and have different, even opposing, effects on them.

Our application concerns tumour–immune competition mediated by transforming growth factor beta (TGF-*β*). The effects of this cytokine depend on the cellular context and the stage of tumour progression [5, 22]. We consider a regime in which TGF-*β* favours tumour growth and impairs the response of activated T cells. Kinetic models have been used to investigate tumour heterogeneity and therapy response [17, 19], and models of intracellular signalling have identified bistable switches in the response to TGF-*β* [25]. At the population level, the effects of TGF-*β* on immune evasion and vaccine response have been studied in systems of ordinary differential equations [4, 27].

The mathematical programme developed here has two complementary components. First, we derive the coupled balances for the active populations and the messengers, and examine which properties of the interaction laws enter the equations for the population sizes and mean activities. We then follow these laws through a formal closure to a system of ordinary differential equations for tumour cells, activated T cells and TGF-*β*. The killing term provides a useful test of this closure. For the constitutive laws adopted here, we show that a single T-cell activity cannot reproduce both the leading term at low tumour density and the saturation level of the response of a heterogeneous population.

The link between the two descriptions is particularly apparent when one varies the clearance rate of TGF-*β*. This parameter enters only the messenger balance. Yet, with the other parameters fixed at the values of Table 1, it determines an interval bounded by two saddle-node bifurcations. Throughout this interval a stable equilibrium with a low tumour burden coexists with a stable equilibrium at high tumour burden. We establish the equilibrium count and determine local stability in the three-dimensional system. For comparison, we retain the same laws for cellular growth, competition and immune killing and remove the messenger feedback. The resulting system has a single positive equilibrium at low tumour density. This comparison allows us to identify the contribution of the feedback to bistability for the constitutive laws and parameters considered here.

**Table 1.** Dimensionless parameters of (4.7). The baseline values were chosen to explore the transition between low tumour burden and tumour escape.

| Parameter | Value | Biological meaning |
|---|---|---|
| *r* | 0.5 | Tumour intrinsic growth rate |
| *K* | 1.0 | Carrying capacity (normalised) |
| *α* | 0.9 | T-cell killing efficacy (Holling III) |
| *g*<sub>1</sub> | 0.15 | Tumour density at half-maximal killing per T cell |
| *σ* | 0.10 | T-cell recruitment |
| *μ* | 0.15 | T-cell natural death rate |
| *β* | 0.30 | TGF-*β* tumour promotion |
| *γ* | 2.0 | TGF-*β* immune suppression |
| *δ*<sub>1</sub> | 0.40 | TGF-*β* production by tumour cells |
| *δ*<sub>2</sub> | 0.03 | TGF-*β* production by T cells |
| *λ*<sub>1</sub> | varies | TGF-*β* clearance rate |

Section 2 describes the modelling assumptions. In Section 3 we derive the kinetic and messenger balances and discuss their moments. Section 4 deals with tumour–immune competition, the closure and the dynamics of the reduced system. Section 5 discusses the scope of the model and possible extensions. Appendix A gives the equilibrium count and the stability analysis for the baseline parameters.

## 2. Conceptual rationale for multiscale model derivation

In a cellular system, direct contact and exposure to a soluble factor may both affect the same cell. The two mechanisms call for different descriptions, since the factor can remain in the medium after the cells that produced it have disappeared.

### 2.1. Phenomenology and scales of description

We consider a large system of interacting entities, hereafter called *active particles* or *a-particles*, organised into functional subsystems (FSs). Each subsystem groups particles that play a comparable role in the collective evolution. Particles belonging to the same FS may differ from one another, but they are described by the same set of microscopic variables.

At the microscopic level, each a-particle is characterised by an internal variable, called its *activity*, which encodes the trait most relevant to the dynamics under consideration. Depending on the application, this variable may represent activation state, aggressiveness, opinion, strategy, or some other internal degree of freedom. We therefore describe each population by its size and its distribution over the activity space.

We also introduce *messengers*, grouped into messenger functional subsystems (MFSs). In biological applications these may be cytokines, chemokines or other signalling molecules. In other contexts they may represent signals carrying information about the environment. We assign a single characteristic activity, the *sub-microscopic activity*, to each MFS and follow its total density in time.

It is useful to distinguish the scale of a process from the level of detail at which we describe it. In the cellular example, we retain the distribution of cell activities. At the molecular scale, a single concentration suffices for each species, whose characteristic activity is fixed.

This choice entails no assumption on the relative time scales. A messenger may be cleared rapidly on the time scale of population growth, or it may persist long enough to influence successive generations of active particles. This distinction will be relevant when we discuss macroscopic reductions.

### 2.2. Interaction mechanisms and mediated dynamics

An a-particle acquires information from other particles and from the messengers present in its interaction domain. In a spatial model this domain may depend on geometry, visibility or sensitivity. In the homogeneous setting considered here, the information available to the particle is drawn from the activity distributions and the messenger concentrations.

We distinguish two stages in an interaction. The first is a stage of *perception*, or information acquisition, which determines the particles an individual can encounter, the frequency of these encounters and the messengers to which it is sensitive. The second is a stage of *response*. Given an encounter, its outcome may depend both on the activity of the individual and on the state of its interaction partner.

An encounter with another a-particle or with a messenger may give rise to

- a conservative transition, in which the particle changes activity and the population size is preserved,
- proliferation, as in the clonal expansion of an immune population, or
- destruction, as in the elimination of a tumour cell by an immune cell.

These mechanisms need not act independently over time. An immune cell, for example, may change its activation state upon exposure to a signal. This event leaves the number of immune cells unchanged but may affect the outcome of a subsequent encounter with a tumour cell. A description in terms of population sizes alone loses this information unless the dependence on activity can be accounted for in the population equations.

At the messenger scale the balance is simpler. An a-particle may produce messengers at a rate that depends on its activity. Since all messengers in an MFS share the same activity, there is no redistribution in that variable. Production and clearance determine the concentration, which in turn affects the response of the a-particles. The emitting and responding particles may belong to the same FS or to different FSs.

### 2.3. From the interaction mechanisms to the model

Figure 1 summarises the steps in the derivation of the model.

**FIGURE 1.**
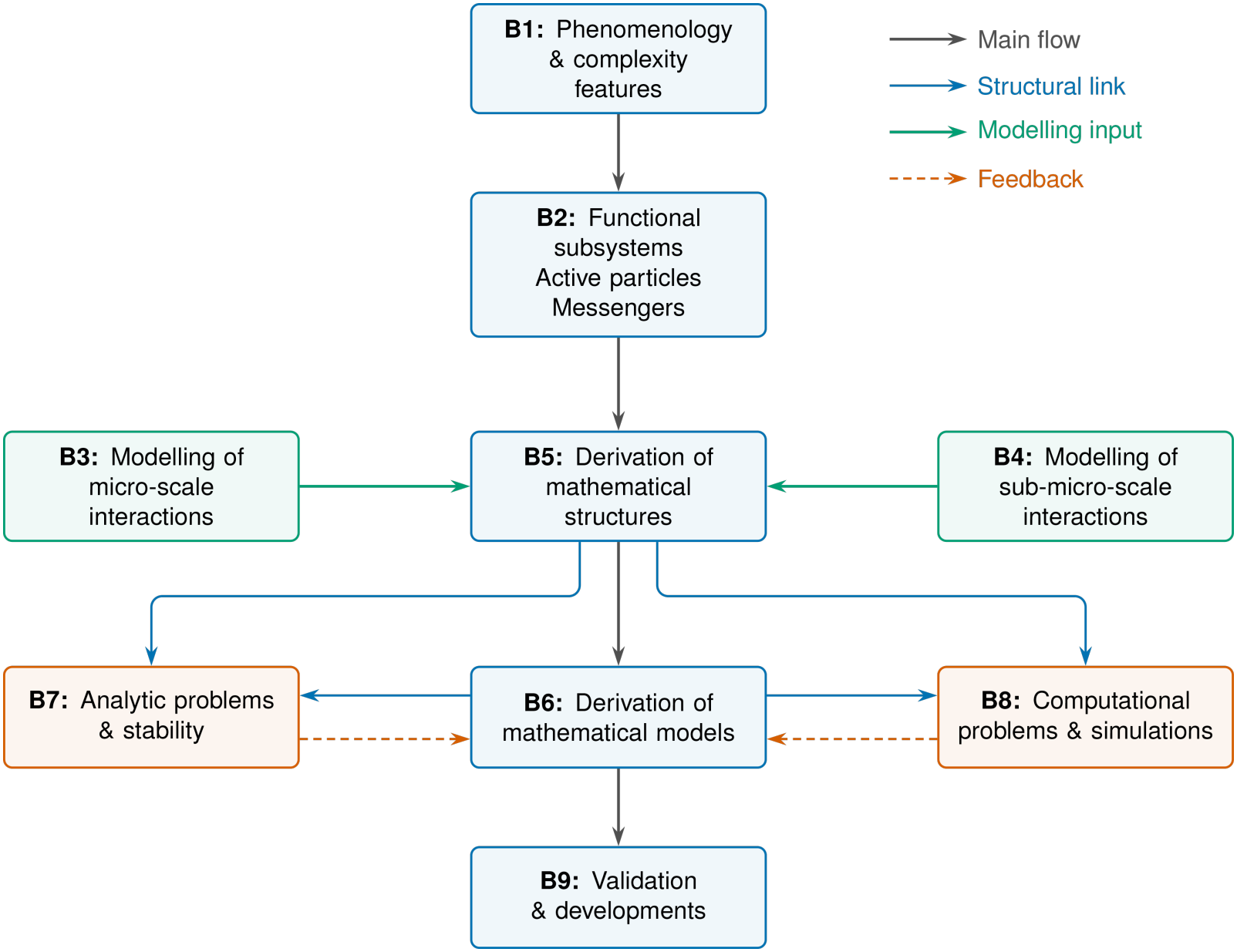
Modelling strategy. The central column runs from the phenomenological description to validation. Blocks B3 and B4 specify the interactions at the two scales. The dashed arrows indicate how analysis and simulation can lead to changes in the model.

The first step is the *phenomenological interpretation* of the system. In B1 one selects the features of the system to be retained [6]. In B2 one identifies the relevant functional subsystems and specifies their state variables. For instance, a signal produced by several cell types calls for a single MFS if the response to that signal is independent of its cellular origin.

The second step is the *modelling of interactions* at the two scales (B3–B4). One prescribes how active particles interact with one another, how they produce or respond to messengers and which of these processes modify activities or population sizes. Inserting these mechanisms into the balance equations leads to the *general mathematical structure* (B5) of Section 3.

Several constitutive laws may be compatible with the same phenomenological description. Knowing that an activated T cell can destroy a tumour cell, for example, still leaves open how the frequency of encounters depends on tumour density. The choice of rates and transition probabilities for a given application, together with the initial data, leads to a *specific model* (B6).

The two parallel steps of *analysis* and *simulation* (B7–B8) may in turn suggest refinements of the constitutive assumptions. In Section 4 we use both to examine the regimes of tumour control and escape for illustrative parameter values. The last step, *validation* (B9), would require comparison with observations and lies beyond the scope of the present study.

## 3. Derivation of multiscale mathematical structures

We now carry out steps B2–B5 of Figure 1 for a spatially homogeneous system. We first specify the state variables and the interaction operators, and then derive the coupled balance equations. Spatial dependence is discussed in Section 5.1.

### 3.1. Representation of the system

Since we restrict ourselves to the spatially homogeneous case, time *t* ≥ 0 is the only independent macroscopic variable. We write ℝ_+_ = [0, ∞) and denote the activity domain by *D*_*u*_ ⊂ *ℝ*. Throughout this section, the indices *i, k* = 1, …, *n* refer to the active subsystems and *j* = 1, …, *m* to the messenger subsystems. Several active subsystems may produce the same messenger, as in Section 4, and a given population may respond to several messengers.

At time *t* ≥ 0, the state of the *i*-th active subsystem is given by the nonnegative distribution function

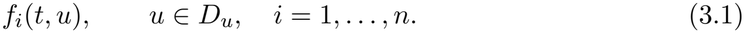

We assume that *D*_*u*_ is measurable and that *f*_*i*_(*t*, ·) has finite mass and finite first absolute moment. The zeroth moment *n*_*i*_, the first moment *m*_*i*_ and the mean activity *a*_*i*_ are given by

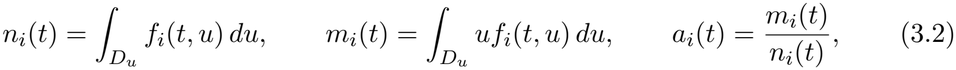

where the last expression is defined for *n*_*i*_(*t*) >0. Thus *n*_*i*_ is the population size, and *f*_*i*_ need not be normalised to one. For a measurable subset *E* ⊂ *D*_*u*_, the integral of *f*_*i*_ over *E* gives the size of the subpopulation with activities in *E*. Only after division by *n*_*i*_(*t*) >0 do we obtain the probability that a particle drawn at random from this FS has activity in *E*.

We denote the densities of the messenger subsystems by

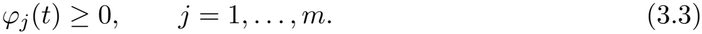

Each MFS has a prescribed sub-microscopic activity *w*_*j*_. Together, (3.1) and (3.3) give a hybrid description, mesoscopic for the active particles and macroscopic for the messengers.

### 3.2. Modelling of interactions

We distinguish interactions among a-particles, the action of messengers on a-particles, and the production and decay of messengers. Square brackets indicate dependence on distributions or concentrations. Round brackets refer to the states involved in an interaction.

#### Interactions among a-particles

Following the usual terminology of KTAP, we distinguish three statistical roles in the description of a binary encounter. The *test* particle specifies the state *u* whose balance is being evaluated. A *candidate* particle in state *u*_∗_ may acquire the state *u* upon interaction with a *field* particle in state *u*^∗^. To evaluate the loss from *u*, we consider the same encounter with the candidate initially in state *u*.

We first describe encounters that preserve the number of particles in each FS. The word *conservative* will always be used in this sense. There is no requirement that the sum of the activities be preserved.

A conservative interaction between a candidate particle in the *i*-th FS and a field particle in the *k*-th FS is modelled by the transition operator

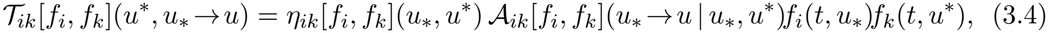

where *η*_*ik*_ ≥ 0 is the encounter rate and *A*_*ik*_ is the conditional probability law of the post-interaction activity. For an absolutely continuous law, its density satisfies

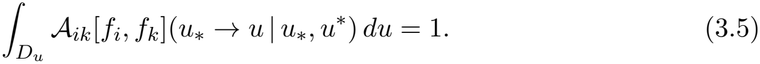

We also allow probability kernels with atoms. In that case *A*_*ik*_(· · ·) *du* is read as a measure in the outgoing activity, and the gain is understood in the weak sense. In particular, the identity transition is the point mass at *u*_∗_. The same convention applies to messenger-induced transitions.

Integration of (3.4) in *u*_∗_ and *u*^∗^ gives the gain at *u* due to field particles in the *k*-th FS. By (3.5), the corresponding loss integrand is

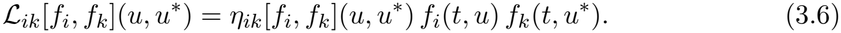

Indeed, the loss counts encounters of particles initially in state *u*, whatever their outgoing activity. An encounter that leaves the activity unchanged contributes equally to gain and loss. This explains why the transition probability no longer appears in (3.6).

Encounters may also generate or remove particles. We introduce the proliferative and destructive operators

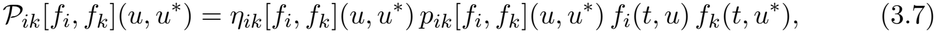

and

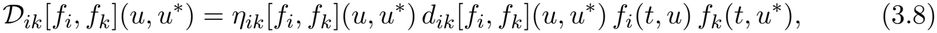

where *p*_*ik*_, *d*_*ik*_ ≥ 0 describe proliferation and destruction, respectively. In (3.7), the new particles inherit the activity of the parent. Allowing offspring to have a different activity would require a further transition law. In (3.8), removal of a particle affects the balance of the *i*-th FS. The effect of the encounter on the field population is specified separately. For instance, the elimination of a tumour cell by an immune cell need not entail the loss of the latter.

#### Action of messengers on a-particles

The test and candidate particles again belong to the *i*-th FS. The role of the field particle is now played by a messenger of the *j*-th MFS. Since all the messengers in this subsystem have the same activity *w*_*j*_, the factor *f*_*k*_(*t, u*^∗^) *du*^∗^ in the encounter law is replaced by the concentration *φ*_*j*_(*t*). The analogue of (3.4) is

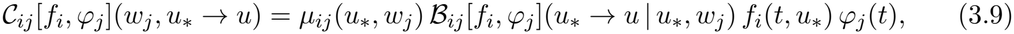

where *µ*_*ij*_ ≥ 0 is the interaction rate and *B*_*ij*_ ≥ 0 is the transition probability kernel, normalised by

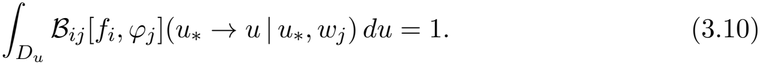

The associated loss term is

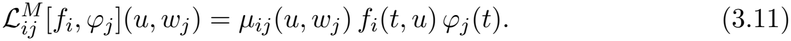

Messenger-induced proliferation and destruction of active particles are modelled by

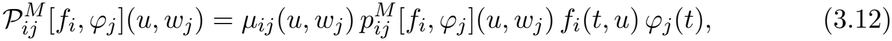

and

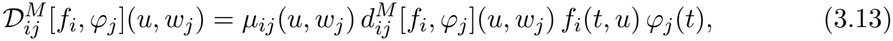

where 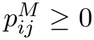 and 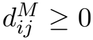. This distinction between mechanisms matters, for example, when modelling suppression of an immune response. A decrease in the activity of individual cells is described by the transition law *B*_*ij*_. A loss of cells from the active population is described by 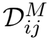. The two mechanisms can have different consequences even if the initial decrease in the response is the same.

#### Production and decay of messengers

The balance at the messenger scale involves two processes, production by the active particles and natural decay or clearance. We neglect interactions among the messengers themselves. Whereas the action of a messenger on a particle requires the messenger to be present, a cell may secrete a signalling molecule into a medium initially free of that molecule. We therefore take the source of the *j*-th messenger due to the *k*-th active population to be

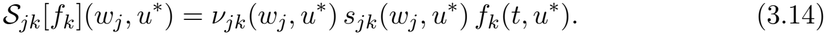

Here *ν*_*jk*_ and *s*_*jk*_ are nonnegative prescribed functions giving the rate of production events and the mean amount released per event. This source is linear in *f*_*k*_. Dependence on *φ*_*j*_ could be included to describe saturation or feedback on secretion. We take the clearance rate per unit concentration to be constant, so that the loss term in the *j*-th messenger equation is −*λ*_*j*_*φ*_*j*_(*t*), with *λ*_*j*_ ≥ 0.

### 3.3. Balance equations for the coupled system

Let *f* = (*f*_1_, …, *f*_*n*_) and *φ* = (*φ*_1_, …, *φ*_*m*_). In the following formulas we omit the arguments in square brackets when they are clear from the indices. We denote the conservative part of the balance in the *i*-th FS by *Q*_*i*_ and the net contribution of proliferation and destruction by *R*_*i*_. Thus

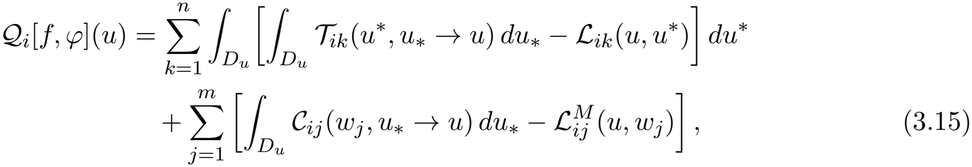

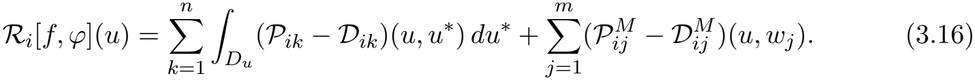

In (3.15) the gain due to active particles involves integration over the activities of both the candidate and the field particle. For the loss, the activity of the candidate is already prescribed. The same reasoning applies to the terms induced by messengers, with one fewer integration in each case since *w*_*j*_ is fixed.

Summing the gains and losses at each activity and balancing production against clearance for each messenger, we obtain

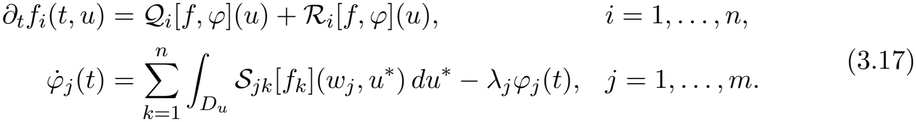

The initial data are 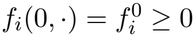 and 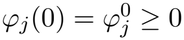. We assume that the rates and kernels are measurable and nonnegative, that the transition laws satisfy (3.5) and (3.10), and that the integrals below are absolutely convergent. These conditions suffice for the formal balances. A well-posedness result would also require control of the dependence of the operators on *f* and *φ*.

#### Interpretation of the messenger balance

Let *P*_*j*_(*t*) denote the total production rate, given by the sum of the integrals in the second equation of (3.17). Variation of constants gives

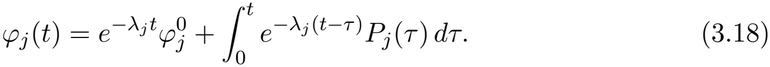

Substitution into the first equation of (3.17) gives an equivalent description in terms of the active populations and their past production of messengers. For *λ*_*j*_ >0, the weight of an earlier secretion event decreases exponentially with the time elapsed since that event. Keeping *φ*_*j*_ as an unknown allows us to account for this dependence on the past by means of a single differential equation for each MFS.

### 3.4. Moment equations

We now examine which of the preceding mechanisms contribute to the equations for the population sizes and which information is lost on passing to these equations.

#### Proposition 3.1

(Balance of population sizes). *Under the preceding assumptions, the zeroth moments of any solution of* (3.17) *for which differentiation under the integral is justified satisfy*

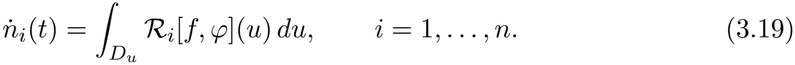

*Proof*. By the normalisations of the two transition laws,

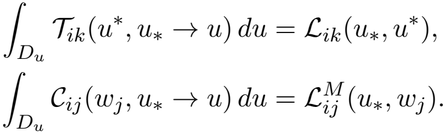

Integrating (3.15) in *u* and applying Fubini’s theorem, we see that each gain cancels the corresponding loss. Thus 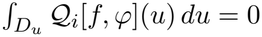, which gives (3.19).

Writing out (3.19) in terms of the constitutive quantities gives

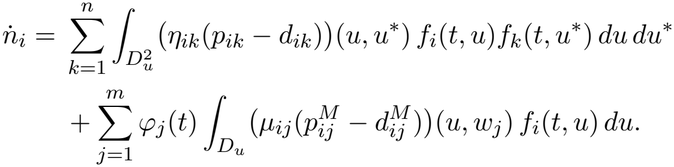

The absence of the transition laws from this expression has a simple interpretation. Moving a particle from one activity class to another leaves *n*_*i*_ unchanged at the time of the transition. It can nevertheless alter subsequent growth if the two classes have different rates of proliferation or destruction.

To follow the change in activity, let *A*_*ik*_(*u*_∗_, *u*^∗^) and *B*_*ij*_(*u*_∗_, *w*_*j*_) be the conditional means of the outgoing activity under 𝒜_*ik*_ and ℬ_*ij*_, respectively. Testing the first equation of (3.17) against *u* gives, formally,

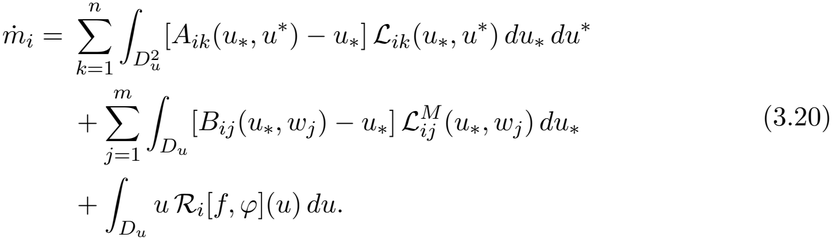

For *n*_*i*_ >0 the mean activity satisfies 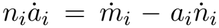. Hence the contribution of proliferation and destruction to 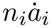 is

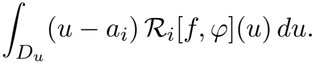

Thus the mean can change even in the absence of activity transitions. Preferential proliferation of particles with above-average activity is one such mechanism.

#### Closure of the moment equations

The balances of *n*_*i*_ and *φ*_*j*_ form a closed system whenever their right-hand sides are determined by these variables. For instance, suppose that the products 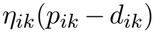 and 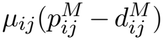 are independent of the particle activities and depend on the distributions only through the population sizes. The terms in the two sums for 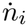 then reduce to the corresponding coefficients multiplied by *n*_*i*_*n*_*k*_ and *n*_*i*_*φ*_*j*_, respectively. Closure follows if, in addition, *ν*_*jk*_*s*_*jk*_ is independent of the activity of the emitting particle.

Even a simple change in the production law may require an additional moment. If *ν*_*jk*_*s*_*jk*_ = *a* + *bu*^∗^ is nonnegative on *D*_*u*_, the contribution of the *k*-th population to *P*_*j*_ is *an*_*k*_ + *bm*_*k*_. In general, the equation for *m*_*k*_ involves still further information on the distributions. One may then retain higher moments or approximate the relevant integrals in terms of a finite number of macroscopic quantities. We adopt the latter approach in Section 4.2.

## 4. Application to tumour–immune competition

We now specialise the general structure of Section 3 to tumour–immune competition in the presence of vaccine-induced immune activation. Two of the mechanisms involved act at different scales. At the cellular scale, activated T cells encounter and destroy tumour cells. At the signalling scale, both populations contribute to the production of TGF-*β*, which in turn affects the two populations.

The interest of this application is twofold. It allows us to trace the dependence of the population equations on the assumptions made about individual encounters. It also provides an example in which changing the clearance rate of a single messenger alters the number and stability of the positive equilibria. The parameter values are illustrative throughout.

### 4.1. Immune competition, vaccines and immunotherapy

#### Phenomenological description

Cancer vaccines aim to stimulate the immune system so that recognition of tumour-associated antigens elicits an effective cytotoxic response. In broad terms, the process involves antigen capture and presentation by dendritic cells, T-cell activation and the subsequent immune attack on tumour cells [23, 27].

Even in the presence of this response, tumour progression may persist. Two mechanisms of immune escape illustrate the distinction between the scales introduced in Section 2. The first involves membrane-bound molecules. Binding of PD-L1 on tumour cells to PD-1 on T cells can inhibit T-cell function upon direct contact. Such a mechanism can be incorporated into an interaction law that depends on the phenotypic states of the two cells.

The second mechanism involves soluble factors. TGF-*β*, in particular, can act beyond the immediate cell–cell contact [5, 22]. Its effects depend on the cellular context, as illustrated in Figure 2. We consider a regime in which the net effect is to favour tumour growth and suppress the response of activated T cells. We describe these effects at the population level, without resolving the intracellular pathways shown in the figure.

**FIGURE 2.**
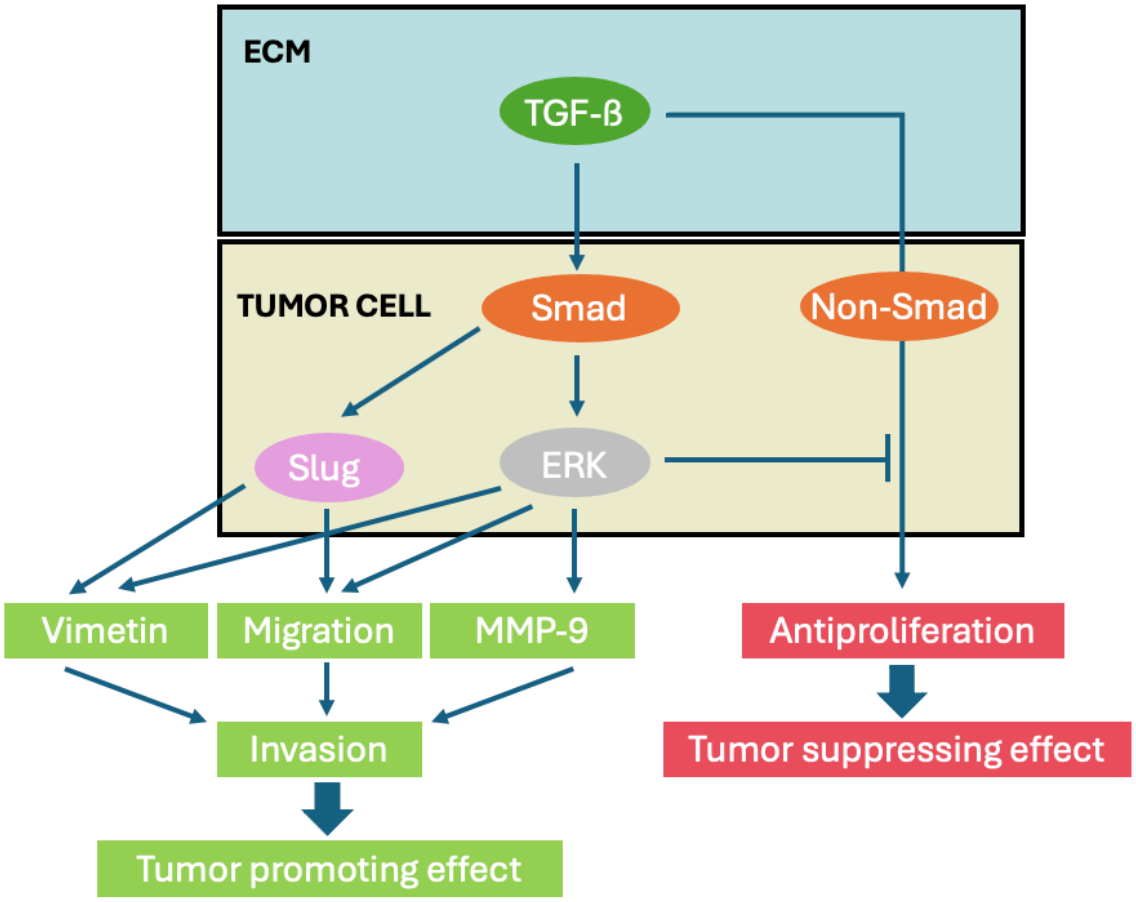
Context-dependent effects of TGF-*β*. The diagram illustrates pathways associated with invasion and inhibition of proliferation. The Smad and non-Smad labels are schematic. For a related diagram in the context of cholangiocarcinoma, see Sritananuwat et al. [24, Fig. 7] (CC BY 4.0). The model represents the net effect on the cell populations.

#### Representation within the multiscale framework

The distribution *f*_1_(*t, u*) describes tumour cells, with *u* representing phenotypic traits relevant to progression and immune evasion. For activated T cells, *f*_2_(*t, u*) describes the distribution of activation and cytotoxic efficacy. We take *D*_*u*_ ⊂ ℝ_+_. The population sizes *n*_1_ and *n*_2_ are the zeroth moments in (3.2).

At the messenger level, we introduce a single MFS associated with TGF-*β*, whose concentration is denoted by *φ*_1_(*t*). In order to isolate the contribution of this messenger, we subsume other signalling pathways in the effective interaction laws. In particular, we do not model checkpoint dynamics explicitly. All variables and parameters are dimensionless. The kernels chosen below are independent of *w*_1_, which we retain in the notation to show how the model fits into (3.17).

#### Derivation of the model

We take *n* = 2 and *m* = 1 in (3.15)–(3.17). In addition to the encounter terms, we include intrinsic sources *S*_*i*_ for processes that occur without an explicit interaction partner. The equations become

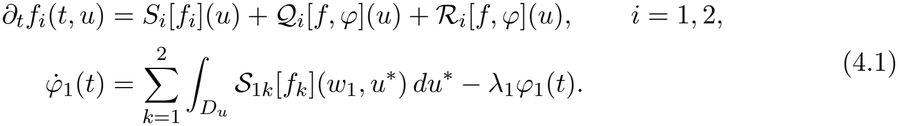

#### Interpretation of the interaction operators

There are several ways of representing a given cellular response in (4.1). Changes in T-cell activation upon contact with tumour cells would enter *Q*_2_ through *T*_21_ and *L*_21_. A change in activation induced by TGF-*β* would enter the same balance through *C*_21_ and 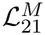. Both mechanisms redistribute cells among activity classes. In contrast, immune-mediated killing of tumour cells contributes to *R*_1_ through *D*_12_, and loss of cells from the activated T-cell population due to the messenger contributes to *R*_2_ through 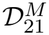.

#### Constitutive choices

Several choices of kernels may lead to the same population equations. We represent suppression by a loss from the activated T-cell population and take both *A*_*ik*_ and *B*_*i*1_ to be identity transitions, so that *Q*_*i*_ = 0. Recruitment and activity-dependent growth and loss may still change the distribution of activities. All proliferative and destructive kernels not specified below are set equal to zero.

The intrinsic source terms are chosen in the form

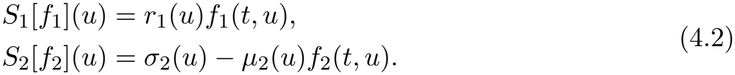

Here *r*_1_(*u*) >0 is the intrinsic net growth rate of tumour cells, *σ*_2_ ∈ *L*^1^(*D*_*u*_) is a nonnegative recruitment profile with positive integral and finite first moment, and *µ*_2_(*u*) >0 is the natural death rate of activated T cells. Vaccination enters the model only through sustained recruitment in *σ*_2_. We distinguish the total influx of activated cells from the distribution of their activities upon recruitment. This distinction will be useful when we pass to the macroscopic equations.

Within the tumour population, competition for resources can lead to cell loss. With a constant encounter rate *η*_11_ = *η*_1_ >0 and destruction kernel *d*_11_ = *d*_1_ >0, we have

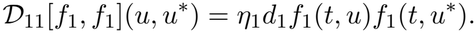

Integrating over *u*^∗^ and subtracting this loss from *S*_1_ gives

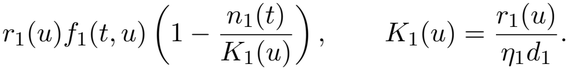

The carrying capacity at a given activity thus inherits the dependence of *r*_1_ on *u*.

For encounters between tumour cells and activated T cells, we distinguish the frequency of encounters from the effectiveness of an encounter in eliminating a tumour cell. With *v* denoting T-cell activity, introduce the two saturating functions

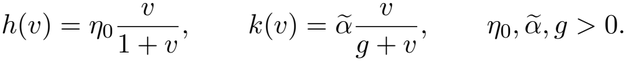

The function *h* describes the effect of T-cell activity on the encounter rate and *k* its effect on killing efficacy. We further assume that, at low tumour density, individual targets are less readily detected. We model this effect by including a factor *n*_1_ in the encounter rate and set

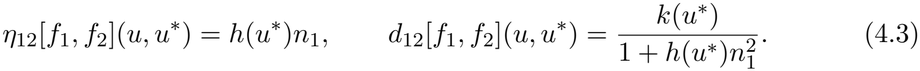

The denominator in *d*_12_ limits the number of targets that a T cell can destroy per unit time. Indeed, it has the form 1 + *η*_12_*n*_1_. With an encounter rate independent of tumour density, say *η*_12_ = *h*(*v*), the same prescription would give a loss per T cell of *k*(*v*)*h*(*v*)*n*_1_*/*(1+*h*(*v*)*n*_1_), a Holling type II response. With (4.3), one factor of *n*_1_ comes from the encounter rate and the other from integration against the tumour distribution. Thus

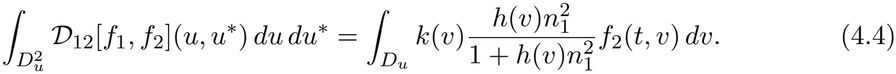

For each *v* >0 the response is now of Holling type III. The two choices have the same limiting killing rate *k*(*v*) at high tumour density but differ in their behaviour when tumour cells are scarce.

For messenger-induced tumour growth and T-cell suppression we take constant encounter rates *µ*_11_, *µ*_21_ >0 in (3.12) and (3.13), and set

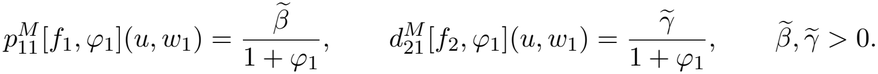

The encounter terms already contain the factor *φ*_1_. The resulting per capita effects are therefore proportional to *φ*_1_*/*(1 + *φ*_1_), a Michaelis–Menten response consistent with finite receptor availability.

Finally, primary messenger production by the two populations is described by

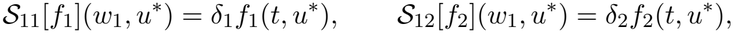

with *δ*_1_ >0 and *δ*_2_ ≥ 0. Integration in *u*^∗^ gives the total production rate *δ*_1_*n*_1_ + *δ*_2_*n*_2_.

### 4.2. Macroscopic closure and qualitative dynamics

#### From the kinetic balances to the population equations

Before introducing an approximation, it is useful to write out the exact balances for the two cell populations. Denote by *K*(*n*_1_, *f*_2_) the integral on the right-hand side of (4.4). Proposition 3.1, with the intrinsic terms in (4.2) added, gives

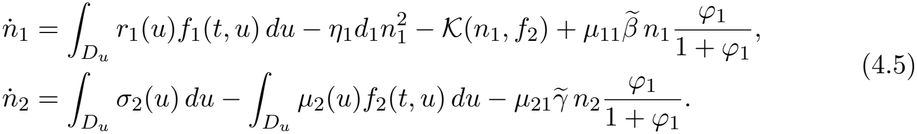

The messenger balance already closes in terms of *n*_1_, *n*_2_ and *φ*_1_. So do the competition term and the two terms describing the action of the messenger on the cells. Three quantities in (4.5) still depend on the activity distributions, namely the intrinsic growth of tumour cells, the natural loss of T cells and the immune-mediated killing of tumour cells.

We choose fixed representative activities *ū*_*i*_ ∈ *D*_*u*_, with *ū*_2_ >0, at which the prescribed coefficients are finite. The monokinetic approximation reads

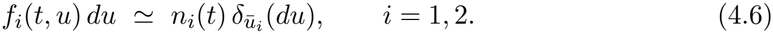

Here 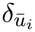is the Dirac measure at *ū*_*i*_. For each of the three contributions just identified, we replace the weighted integral 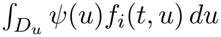 by *n*_*i*_(*t*)*ψ*(*ū*_*i*_). The prescribed recruitment profile *σ*_2_ is integrated directly.

Even if all the T cells initially had the same activity, recruitment with profile *σ*_2_ would introduce cells with other activities. We therefore use (4.6) solely as a formal moment closure. The representative activities are held fixed while the population sizes and messenger concentration evolve.

Writing *X* = *n*_1_, *T* = *n*_2_ and *φ* = *φ*_1_, we obtain

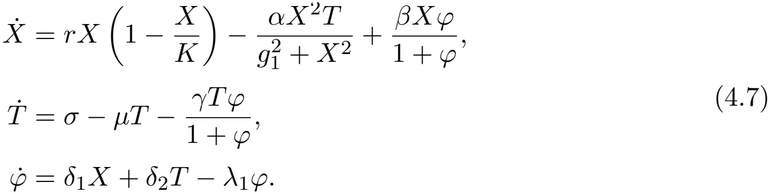

In particular, (4.4) becomes *k*(*ū*_2_)*X*^2^*T/*(*h*(*ū*_2_)^−1^ + *X*^2^). The macroscopic coefficients are

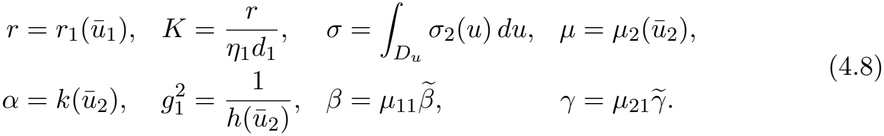

The production and clearance coefficients *δ*_1_, *δ*_2_, *λ*_1_ are unchanged. In particular, *g*_1_ is the tumour density at which the killing rate per T cell reaches half its maximum. The carrying capacity *K* refers to the tumour population in the absence of both immune killing and messenger-induced growth.

The messenger acts on the tumour through two routes. It increases the growth rate directly through the term proportional to *β*. It also increases the rate at which cells leave the activated T-cell population, thereby weakening immune killing. Conversely, an increase in the tumour population raises messenger production. The equilibrium analysis below examines how this feedback depends on clearance.

#### Relation to population models

Rutter and Kuang [23] use a saturating killing term that is linear to leading order at low tumour burden, for fixed T-cell density. With the choices in (4.3), the corresponding loss is quadratic in *X* near the origin. In particular, for bounded *T* its contribution to the per capita tumour growth rate tends to zero as *X* → 0. This difference at low tumour burden will determine the stability of the tumour-free equilibrium.

#### Positivity and bounds

Throughout the analysis of (4.7) we assume

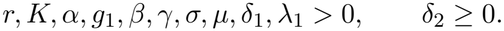

For later use set *K*_*β*_ = *K*(1 + *β/r*) and define

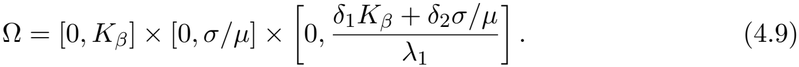

##### Proposition 4.1.

*For every initial state in* 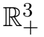, *system* (4.7) *admits a unique global solution in* 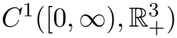. *Moreover, T* (*t*) >0 *for t* >0, *and X* (*t*) >0 *if X* (0) >0. *The set* Ω *is positively invariant and attracts every trajectory in* 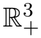.

*Proof*. The vector field is smooth on the open set *φ* >− 1. Local existence and uniqueness follow from the Cauchy–Lipschitz theorem. On the faces *X* = 0, *T* = 0 and *φ* = 0 of the nonnegative octant the corresponding components of the vector field are 0, *σ* and *δ*_1_*X* + *δ*_2_*T*, respectively. The octant is therefore positively invariant. Since 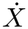 has a factor *X*, a solution starting with *X*(0) >0 remains positive in this component. Also,

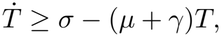

so scalar comparison gives *T* (*t*) >0 for positive times in the interval of existence. Since 0 ≤ *φ/*(1 + *φ*) ≤ 1, the first two equations of (4.7) imply

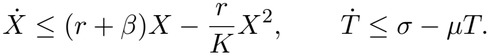

Set *M*_*X*_ := max{*X*(0), *K*_*β*_} and *M*_*T*_ := max{*T* (0), *σ/µ*}. Scalar comparison yields 0 ≤ *X*(*t*) ≤ *M*_*X*_ and 0 ≤ *T* (*t*) ≤ *M*_*T*_ on the maximal interval of existence. The messenger equation then gives

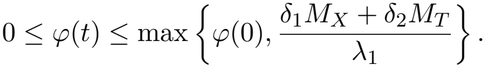

These bounds exclude finite-time blow-up and give positive invariance of Ω when the initial state belongs to it.

The same comparisons imply

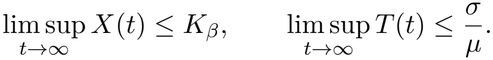

For each *ε* >0, these bounds give *X*(*t*) ≤ *K*_*β*_ + *ε* and *T* (*t*) ≤ *σ/µ* + *ε* for all sufficiently large *t*. Scalar comparison for the messenger yields

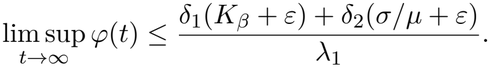

Letting *ε* ↓ 0 yields the upper endpoint of the third interval in (4.9). It follows that

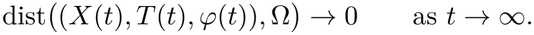

### Equilibria

We use a superscript ∗ for equilibrium values and write *s* = *φ/*(1 + *φ*) and *d*(*s*) = *µ* + *γs*. At equilibrium, the last two equations of (4.7) give

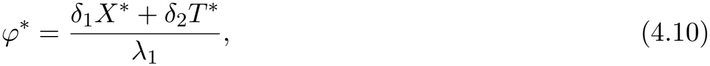

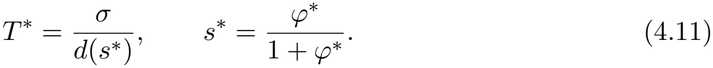

In particular, there is always a tumour-free equilibrium. Indeed, for *X*^∗^ = 0 the equation *λ*_1_*s/*(1 −*s*) = *δ*_2_*σ/d*(*s*) has exactly one solution in [0, 1), by monotonicity. The eigenvalue transverse to the invariant plane *X* = 0 is *r* + *βs*^∗^ >0. This equilibrium is therefore unstable. In what follows, *immune control* means persistence at a low, strictly positive tumour density.

For a positive equilibrium we can use *s* ∈ (0, 1) as a parameter. Write

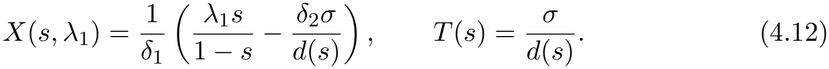

For each *λ*_1_ >0, *X*(*s, λ*_1_) is strictly increasing in *s*. Dividing the tumour balance by *X* and substituting (4.12), we obtain the scalar equation

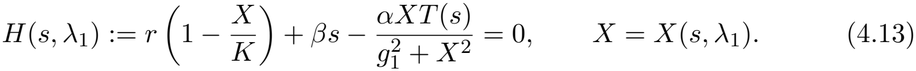

Every root in (0, 1) gives a positive equilibrium, since *H* >0 whenever *X* ≤ 0. Conversely, each positive equilibrium determines one such root.

When tumour cells are the sole producers of the messenger (*δ*_2_ = 0), the ratio Λ = *λ*_1_*/δ*_1_ determines the equilibrium relation *φ*^∗^ = *X*^∗^*/*Λ. In this case *s*^∗^ = *X*^∗^*/*(Λ + *X*^∗^) and (4.13) reduces to

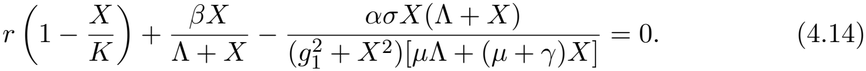

When both populations produce the messenger, the accuracy of this simplification depends on the equilibrium under consideration. Indeed, for *X*^∗^ >0 and Λ = *λ*_1_*/δ*_1_ we have

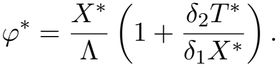

A small value of *δ*_2_*/δ*_1_ alone need not justify neglecting T-cell production, particularly at low tumour burden. We retain both sources of TGF-*β* throughout the analysis and numerical study below, with the baseline values given in Table 1.

#### The two folds

We denote the low-tumour and escape equilibria by *E*_coex_ and *E*_esc_, respectively, and the intervening saddle by *E*_sad_, whenever these equilibria coexist. We write *λ*_*c*_ and *λ*_upper_ for the lower and upper fold values in the continuation parameter *λ*_1_.

##### Proposition 4.2

(Positive equilibria at the baseline values). *Fix the parameters in Table 1 except for λ*_1_ *>* 0. *System* (4.7) *has precisely two saddle-node bifurcations of positive equilibria, with*

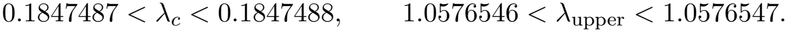

*For λ*_*c*_ *< λ*_1_ *< λ*_upper_ *there are three positive equilibria. In order of increasing tumour density they are a locally asymptotically stable equilibrium, a saddle with a one-dimensional unstable manifold, and a locally asymptotically stable equilibrium. For* 0 *< λ*_1_ *< λ*_*c*_ *or λ*_1_ *> λ*_upper_ *there is a unique positive equilibrium, which is locally asymptotically stable. At each fold a saddle-node coexists with a single locally asymptotically stable positive equilibrium*.

The proof is given in Appendix A. To interpret the diagram, observe that for fixed *λ*_1_, *X*(*s, λ*_1_) and *s/*(1 − *s*) increase with *s*, whereas *T* (*s*) decreases. Thus, of the two stable states, the one with the larger tumour burden also has the higher messenger concentration and the smaller activated T-cell population.

At low clearance rates the only positive equilibrium is the escape state. As clearance increases through *λ*_*c*_, *E*_coex_ and *E*_sad_ appear together at *X*^∗^ ≃ 0.0926. At the upper fold, *E*_sad_ and *E*_esc_ meet at *X*^∗^ ≃ 0.7140, leaving the low-tumour branch as the only positive equilibrium branch for larger clearance rates.

For instance, at *λ*_1_ = 0.30 the three tumour densities are approximately 0.0425, 0.2122 and 1.2809. The ratio *δ*_2_*T* ^∗^*/*(*δ*_1_*X*^∗^) of the two contributions to messenger production is about 0.564 at *E*_coex_ and 0.00414 at *E*_esc_. Thus, using (4.14) in place of (4.13) would neglect a substantial source of TGF-*β* on the low-tumour branch at this clearance rate.

##### Remark 4.3

(Messenger-free comparison). We remove the messenger equation and set *φ* = 0 in the two cellular equations. This is a separate system, since *φ* = 0 is not invariant under (4.7) when *δ*_1_*X* + *δ*_2_*T >* 0. At an equilibrium with *X >* 0 we have *T* = *σ/µ* and

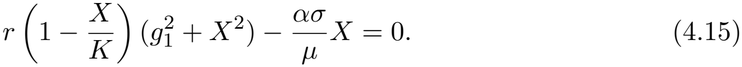

For Table 1, multiplication by two gives

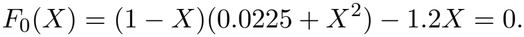

Since 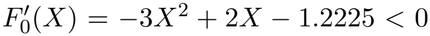 and *F*_0_(0) *>* 0 *> F*_0_(1), there is precisely one positive equilibrium. It has *X*^∗^ ≃ 0.01869 and *T* ^∗^ = 2*/*3. The Jacobian is triangular with diagonal entries 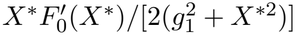 and −*µ*, both negative. Thus the equilibrium is locally asymptotically stable.

In fact, for these coefficients every solution of the messenger-free system with *X*(0) *>* 0 and *T* (0) ≥ 0 converges to this equilibrium. Positivity and boundedness follow from the same scalar comparisons as in Proposition 4.1. Since *T* (*t*) = *T* ^∗^ + (*T* (0) − *T* ^∗^)*e*^−*µt*^, the per capita tumour growth rate

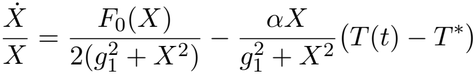

converges uniformly as a function of *X* on every bounded interval to the first term on the right. Fix 0 *< ε < X*^∗^ and an upper bound *B > X*^∗^ + *ε* for *X*(*t*). Since *F*_0_ is strictly decreasing, there are *c*_*ε*_ *>* 0 and *t*_*ε*_ such that, for *t* ≥ *t*_*ε*_,

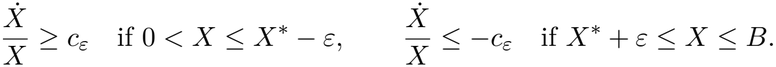

Integrating these inequalities for log *X* shows that *X*(*t*) enters [*X*^∗^ − *ε, X*^∗^ + *ε*] in finite time and remains there. Letting *ε* tend to zero proves the assertion.

#### Numerical continuation and time-dependent simulations

We compute equilibria from the polynomial obtained by clearing denominators in (4.13) and locate the folds by scanning and bisection. Time integrations use adaptive solvers with relative and absolute tolerances (10^−9^, 10^−11^), except in Figure 3B, where they are (10^−10^, 10^−12^), and Figure 4A, where they are (10^−8^, 10^−10^). The integration horizon is *t* = 5000 for parameter sweeps. The time series cover the shorter intervals shown on their axes.

**Figure 3.**
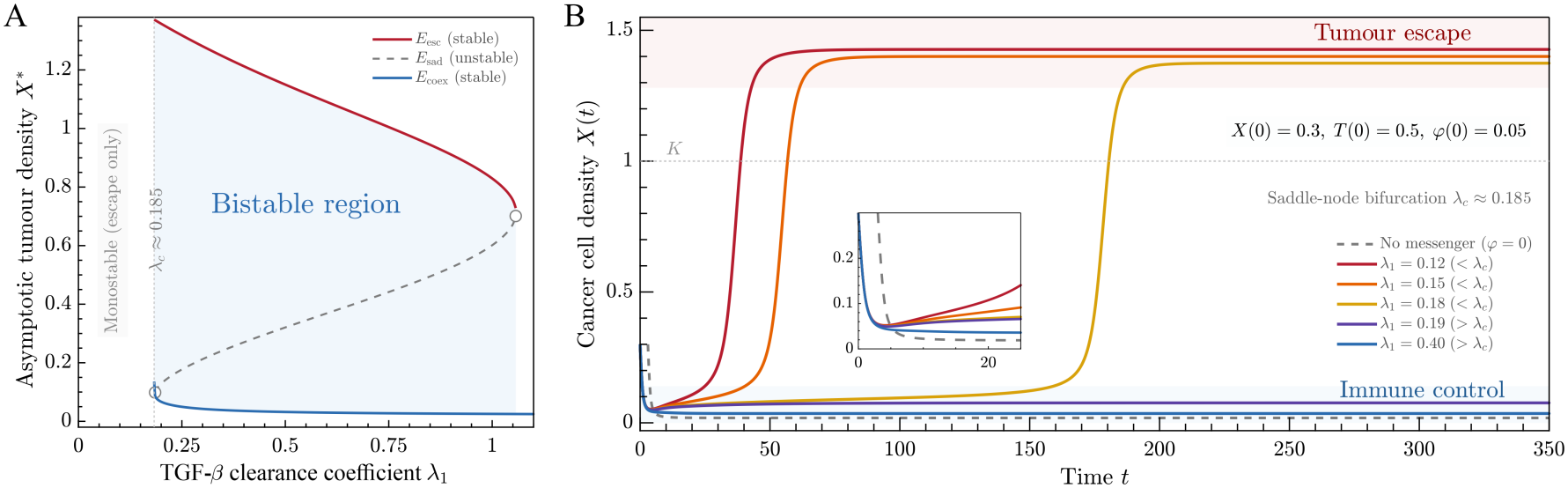
Effect of messenger clearance. A. Positive equilibria of (4.7). Solid curves denote stable equilibria, the dashed curve denotes the saddle, and open circles mark the folds. Shading indicates the bistable interval. B. Tumour density for *λ*_1_ = 0.12, 0.15, 0.18, 0.19, 0.40 and (*X*(0), *T* (0), *φ*(0)) = (0.30, 0.50, 0.05). The dashed curve gives the messenger-free comparison with the same initial cell densities. The inset shows the initial decline. Other parameters are as in Table 1.

**Figure 4.**
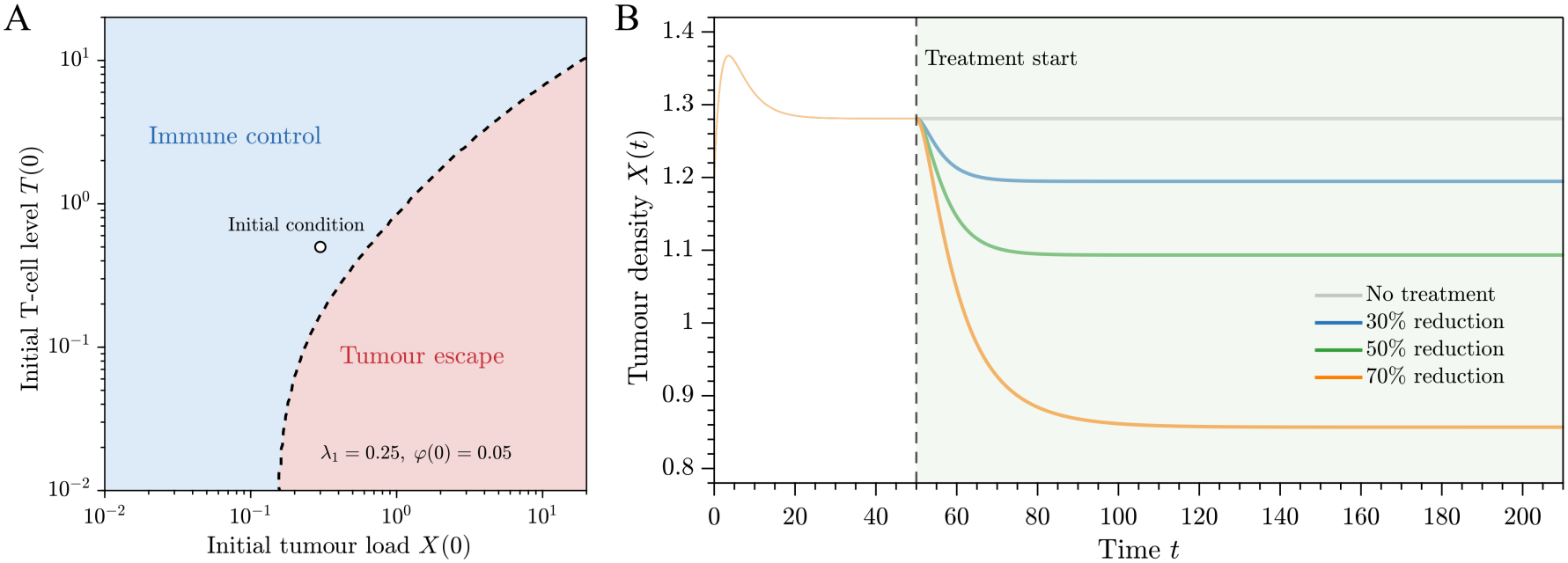
Dependence on initial data and on messenger production. A. Outcomes for initial cell densities (*X*_0_, *T*_0_) at *λ*_1_ = 0.25 and *φ*_0_ = 0.05. Blue and pink denote immune control and escape. The dashed curve is the 0.5 contour of the smoothed terminal tumour density. The open circle marks (0.30, 0.50). B. At *λ*_1_ = 0.30 and initial state (1.20, 0.05, 5.00), we replace *δ*_1_ by (1 − *ε*)*δ*_1_ at *t* = 50, with *ε* = 0, 0.3, 0.5, 0.7 (grey, blue, green and orange). Other parameters are as in Table 1.

Figure 3A shows the positive equilibria as functions of the clearance rate. Panel B complements the diagram by following trajectories from a common initial state. The initial decrease in tumour density is similar for several of the clearance rates, although the subsequent evolution differs markedly. At *λ*_1_ = 0.18, just below the lower fold, the tumour density remains low for a long time before rising to the escape state. At *λ*_1_ = 0.19 the trajectory approaches the low-tumour equilibrium, although a stable escape equilibrium still exists.

Within the bistable interval, the equilibrium diagram alone cannot tell us which of the two stable states will be approached from given initial data. Figure 4A illustrates this dependence at *λ*_1_ = 0.25 in the plane *φ*(0) = 0.05. The saddle has a two-dimensional stable manifold. Wherever this manifold intersects the plane transversely, their intersection is locally a curve. The contour separating the two computed outcomes is consistent with such a section, although its construction from terminal tumour densities does not determine the invariant manifold itself.

In Figure 4B the trajectory approaches the escape state before the change at *t* = 50. Reducing the production rate *δ*_1_ lowers the eventual tumour burden in all three simulations. Even the largest reduction considered leads to a high-tumour state, with *X* close to 0.857 at the end of the simulation. Thus, for these initial data, the decrease in tumour burden is compatible with persistence of the escape regime.

We next vary the tumour promotion coefficient *β* as well as *λ*_1_. Both computed folds move towards higher clearance rates as *β* increases (Figure 5A). On the slice *λ*_1_ = 0.30, the low-tumour equilibrium and the saddle coalesce at *β*_upper_ ≃ 1.612 (panel B). Only the escape branch is detected beyond this fold in the sampled range.

**Figure 5.**
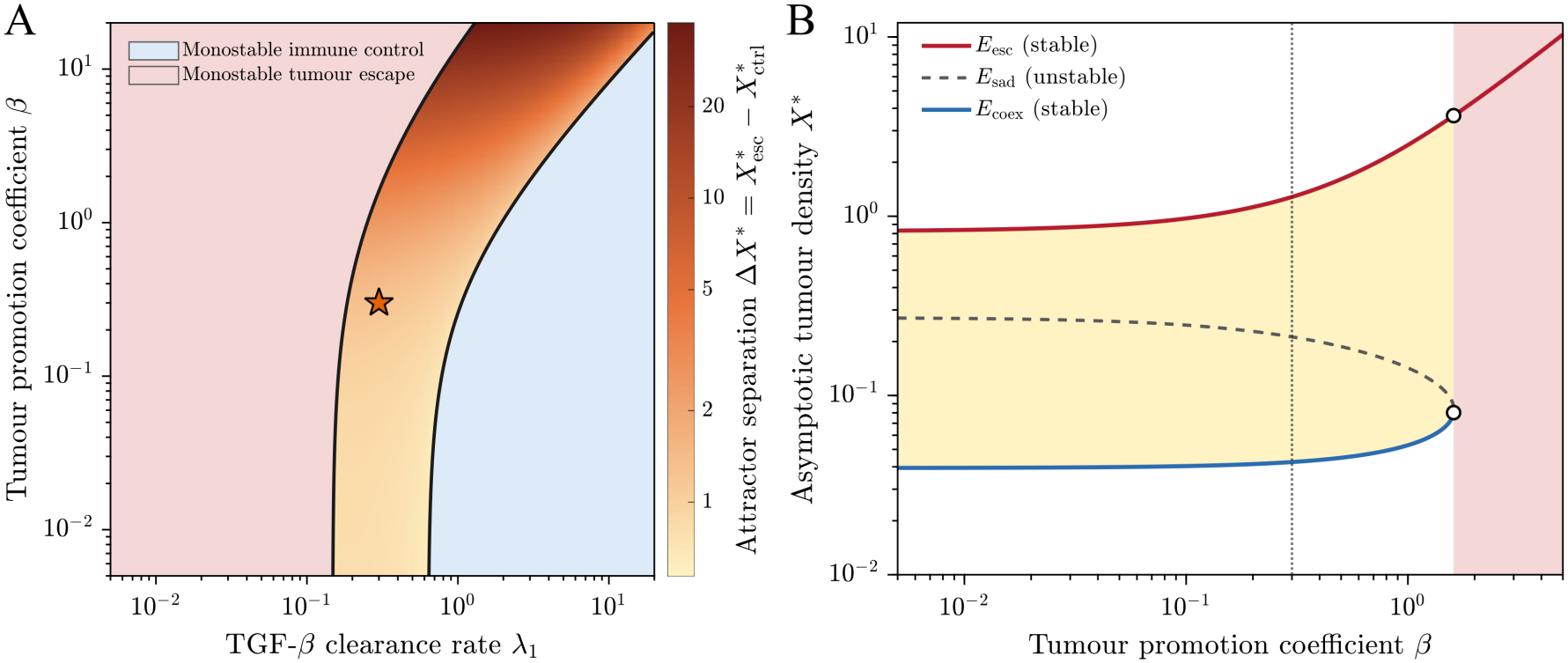
Numerical continuation in clearance and tumour promotion. A. The solid curves mark folds. Between them the colour scale estimates 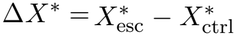 from the initial states (1.20, 0.05, 5.00) and (0.05, 0.50, 0.01), where 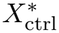is the tumour density at *E*_coex_. Outside this region pink and blue indicate escape and control, respectively. The star marks (*λ*_1_, *β*) = (0.30, 0.30). B. Equilibria at *λ*_1_ = 0.30. Open circles mark the last sampled low-tumour equilibrium before the fold and the escape equilibrium at the same *β*. The dotted line marks *β* = 0.30. Remaining parameters are as in Table 1.

#### Relaxation near the lower fold

Let *ζ*_1_, *ζ*_2_, *ζ*_3_ be the eigenvalues of the Jacobian of (4.7) at *E*_coex_. We denote the spectral abscissa by *ρ* = max_*j*_ Re *ζ*_*j*_ and, for *ρ <* 0, the linear relaxation time by *τ* = 1*/* |*ρ*|. For each sampled value of *γ* let *λ*_1,*c*_ denote the lower fold, so that *λ*_1,*c*_ = *λ*_*c*_ for *γ* = 2. We use *τ*_ref_ = 5000*/* log(10^8^) ≃ 271.4 as a reference time constant. A unit exponential with this time constant decays to 10^−8^ by *t* = 5000.

In Figure 6A, *ρ* is negative at every sampled equilibrium. For *γ* = 0.5 a complex conjugate pair occurs on two disjoint intervals of the sample. For each of the other seven values of *γ* we detect one such interval. All eight branches have real spectra at the largest clearance rates shown.

**Figure 6.**
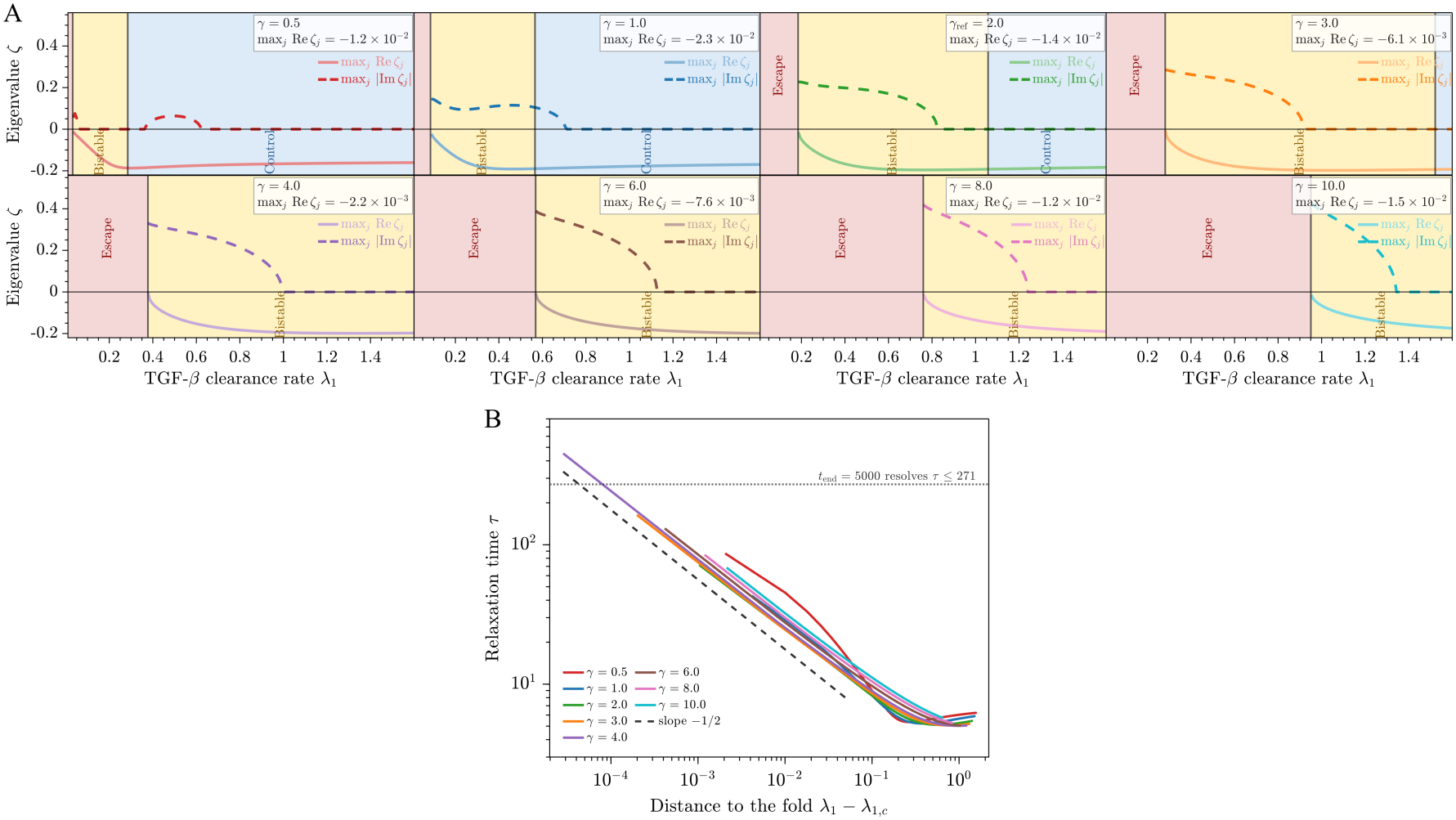
Local stability and relaxation on the low-tumour branch. A. Solid and dashed curves give *ρ* and max_*j*_ |Im *ζ*_*j*_|, respectively, for *γ* = 0.5, 1, 2, 3, 4, 6, 8, 10. Boxed values are the maxima of *ρ* over each sample. Pink, yellow and blue indicate escape, bistability and control. B. Relaxation time versus distance from the lower fold. Colours identify *γ* as in A. The dashed line has slope −1*/*2 and the dotted line marks *τ*_ref_. Remaining parameters are as in Table 1.

For the baseline parameters, the scaling of the relaxation time near the lower fold follows from the proof in Appendix A. Let *s*_*c*_ denote the value of *s* at this fold. Along the equilibrium curve, *λ*_1_ − *λ*_*c*_ has a quadratic zero at *s*_*c*_, whereas the determinant in (A.3) has a simple zero there since *H*_*s*_ = 0 and *H*_*ss*_ ≠ 0 at the fold. Two eigenvalues stay away from the imaginary axis and the third tends to zero. Hence on the stable branch *τ* is asymptotic to a positive constant times (*λ*_1_ − *λ*_*c*_)^−1*/*2^.

Figure 6B compares the computed relaxation times with this scaling for each sampled value of *γ*, using the corresponding lower fold. On a uniform grid of 200 clearance rates from 0.01 to 1.60, including the endpoints, a fit of log *τ* against log(*λ*_1_ − *λ*_1,*c*_) at the first ten sampled points above each fold gives eight slopes with mean −0.4925 and standard deviation 0.0317 (divisor eight). These fits describe linear relaxation near the stable equilibrium. The long transient observed below the fold in Figure 3B occurs after that equilibrium has disappeared and is outside the scope of the linearisation.

*Remark* 4.4. Proposition 4.2 concerns the positive equilibria of (4.7) with only *λ*_1_ varying. The basin sections and the sweeps in *β* and *γ* are numerical. Local stability does not exclude other attractors, and the closure gives no conclusion about bifurcations of the full kinetic system.

## 5. Discussion and perspectives

### Comparison with tumour–immune models

At the macroscopic level, system (4.7) belongs to the class of nonlinear tumour–immune interaction models studied by Kuznetsov et al. [21] and subsequently extended to include immunotherapy [20]. Models of immune evasion and vaccine response have incorporated TGF-*β* explicitly [4, 27]. Our starting point is the balance of encounters at the cellular and messenger scales.

The derivation singles out two assumptions whose effects can be examined separately. The dependence of the encounter rate on tumour density in (4.3) accounts for the weak effect of immune killing at low tumour burden. This feature persists in the absence of the messenger. The feedback through TGF-*β* affects both the growth of the tumour and the size of the activated T-cell population. For the coefficients of Table 1, removing this feedback leaves a single positive equilibrium attracting all solutions with *X*(0) *>* 0, whereas retaining it allows two locally attracting states to coexist.

### Scope of the comparison

At equilibrium the concentration is constrained by (4.10). Substituting that relation into the cellular equations gives exactly the cellular components of the equilibria of the three-dimensional model. Removing the messenger altogether changes the equilibrium equations. Thus the comparison identifies an effect of feedback on the number of equilibria. Stability and relaxation, on the other hand, depend on the evolution equations, and we have used the full three-dimensional Jacobian to study them.

### Limitations of the present models

Spatial homogeneity leaves out tissue architecture, infiltration barriers and concentration gradients. The monokinetic closure suppresses variations of activity within each population. Moreover, only one messenger is modelled dynamically, and the parameters have not been estimated from experimental or clinical data. In particular, the two clearance thresholds describe the dynamics of the specified model and have no direct clinical interpretation. These restrictions suggest several directions for further work.

### 5.1. From spatial homogeneity to spatial dynamics

One way to introduce space is to let ***x*** ∈ Σ ⊂ ℝ^*d*^ and ***v*** ∈ ℝ^*d*^ denote position and velocity. The unknowns then take the form

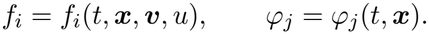

Let *M*_*i*_ *>* 0 denote the mass of a particle in the *i*-th FS, **F**_*i*_ the effective force, and *I*_*i*_ the spatial counterpart of the interaction operator in (3.17). A possible transport equation is

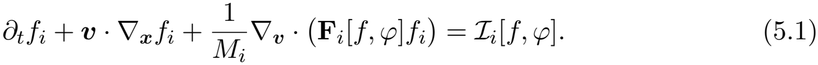

For a force independent of velocity, the third term reduces to 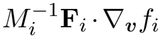. For a diffusible messenger with diffusivity *κ*_*j*_ *>* 0, the local counterpart of the second equation in (3.17) would be

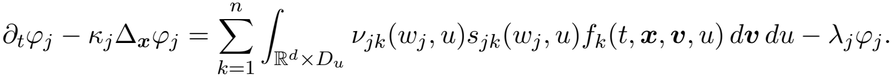

This choice assumes that production is local in space and independent of cell velocity. In a bounded tissue domain the model would also require boundary conditions for cell motion and messenger transport.

In immuno-oncology one could then distinguish regions that T cells can infiltrate from regions in which their access to tumour cells is restricted. A soluble factor produced in either region may diffuse into the other. The geometry of the domain and the relative rates of cell motion, diffusion and clearance would thus enter the problem of tumour control.

Analytically, one has to combine transport in (***x, v***) with nonlocal interactions in activity, while preserving positivity and obtaining suitable a priori bounds. A macroscopic description would require a choice of scaling for both cell motion and messenger diffusion. The resulting fluxes would have to be derived together with the production and response terms that couple the two populations to the messenger.

### 5.2. Dynamics on networks

Alternatively, we may localise the populations on a network. At each node *l* = 1, …, *N*, the unknowns *f*_*il*_(*t, u*) and *φ*_*jl*_(*t*) describe the activity distribution of the *i*-th FS and the density of the *j*-th MFS. Within a node the balance equations have the form (3.17). Active particles may migrate between nodes at rates depending on their activity, while messengers may spread along different edges or at different rates.

For example, consider compartments of equal volume and let 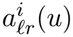 be the rate at which a particle of the *i*-th FS moves from node *l* to node *r* without changing its activity. The corresponding contribution to the equation for *f*_*il*_ is

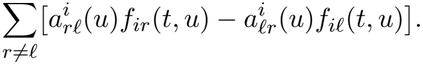

Summing over the nodes cancels these terms, even for directed migration. The redistribution may nevertheless alter total messenger production if secretion rates differ between compartments.

In immunology, the nodes may represent tissue compartments or vascularly connected regions. In epidemiology, they may represent geographical regions or mobility hubs, and the messengers may convey local alerts. A natural question is how differences between the two transport networks affect the persistence of locally stable states.

### 5.3. Macroscopic limits and open analytical problems

The moment equations in Section 3.4 suggest retaining the mean and variance of the activity in addition to the size of each population. The killing term in (4.4) illustrates what can be lost when a single activity is assigned to all activated T cells.

#### The effect of heterogeneity on immune killing

Fix a T-cell distribution of mass *T >* 0 and denote by *V* the activity of a cell sampled from the normalised distribution *f*_2_(*t,v*) *dv/T*. Vary the tumour density *X* while keeping this distribution fixed. Since *h* and *k* are bounded and both vanish at zero, dominated convergence gives

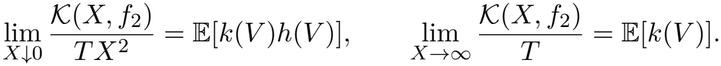

Could one choose a single representative activity to reproduce both limits? For the functions in Section 4.1, write

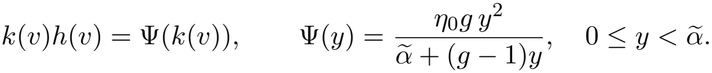

The function Ψ is strictly convex, since

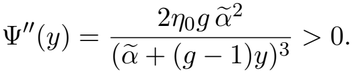

If the activity distribution is nondegenerate, strict monotonicity of *k* and Jensen’s inequality give

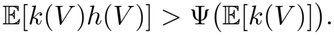

Consequently, any representative activity *ū*_2_ matching the saturation level, *k*(*ū*_2_) = E[*k*(*V*)], underestimates the leading coefficient of immune killing at low tumour density. This comparison holds for fixed microscopic coefficients and a fixed activity distribution. It gives no estimate of the displacement of the folds when the distribution itself evolves.

#### Well-posedness and long-time dynamics

Even in the homogeneous setting, the operators in (3.17) combine nonlocal interactions in activity with nonlinear dependence on the distributions and scalar concentrations. A first question is which bounds on the rates and which continuity assumptions on this dependence ensure existence, uniqueness, positivity and continuous dependence on the data. A formulation in spaces of measures would accommodate deterministic transitions as well as distributed recruitment.

A second question concerns the persistence of the two stable equilibria and the saddle when the activity distributions evolve. Do the kinetic equations admit corresponding stationary distributions? If so, does the stable manifold of a saddle separate the basins of the two attracting states in a suitable space of distributions?

#### Fast messenger dynamics

There are two distinct ways of making the messenger respond rapidly. If we increase *λ*_1_ at fixed production rates, (3.18) and the bounds in Proposition 4.1 give

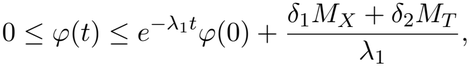

where *M*_*X*_ and *M*_*T*_ are the bounds in the proof of that proposition. Thus for fixed initial data the messenger concentration tends to zero uniformly for *t* ≥ *t*_0_ *>* 0.

If production and clearance are accelerated by the same factor, the last equation of (4.7) becomes

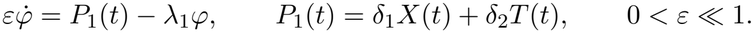

For fixed initial data the cellular bounds are independent of *ε*. The first two equations then give 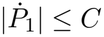 with *C* independent of *ε*, since the response to *φ* is bounded. Applying variation of constants to *φ* − *P*_1_*/λ*_1_ yields

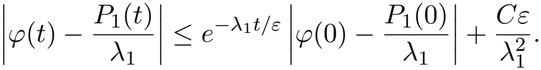

After the initial transient the messenger tracks the current production rate divided by the clearance rate. The resulting quasi-steady approximation retains the feedback and, by (4.10), preserves the equilibrium equations exactly. Comparing the long-time dynamics near a fold requires more than this estimate on the messenger concentration.

### 5.4. Active systems with messengers beyond immunology

A simple example outside immunology is provided by opinion dynamics with mediated information. The activity *u* represents the opinion of an individual, while a messenger records information collected from the population and made available to its members. Suppose, for instance, that *u* ∈ [−1, 1] and two signals convey the views expressed on either side of the origin. Taking the two production weights in (3.14) proportional to max{*u*, 0} and max{−*u*, 0} distinguishes a population concentrated near zero from one equally divided between the two extremes, even though both may have the same mean opinion.

The distinction between perception and response made in Section 2.2 is useful here. The production weights and clearance rates determine which opinions are represented in the signals and for how long. The kernels *B*_*ij*_ describe how each individual responds to the information received.

A related question concerns *state- and distribution-dependent interaction domains*. In (3.4), the encounter rate *η*_*ik*_[*f*_*i*_, *f*_*k*_] may already depend on the activity distributions. The application uses this dependence through *n*_1_(*t*). A model with restricted perception could instead make the encounter rate depend on the mass within a neighbourhood of the candidate’s activity. The perception of a signal may be restricted in a different way, since the interaction rate *µ*_*ij*_(*u, w*_*j*_) already distinguishes particles according to their sensitivity to a given messenger.

Finally, the *interaction laws themselves* may evolve through learning or regulation. Prescribing how a kernel depends on the present distributions is one possibility. If past exposure changes the response to future signals, one may also need an evolution equation for the kernel itself. Such an equation must preserve nonnegativity and, for the transition laws, the normalisations (3.5) and (3.10). Whether the adaptation is slow enough to justify keeping the kernels fixed over a given time interval is then a separate question.

In each case one may ask which features of the interaction laws can be inferred from population data. In the tumour–immune example, (4.8) shows that the encounter rate *η*_1_ and the destruction coefficient *d*_1_ enter the macroscopic equations only through their product. A change in one can be offset by a reciprocal change in the other, leaving every trajectory of (4.7) unchanged. Distinguishing the two would require information at the level of encounters.

#### Final perspective

In the tumour–immune system the clearance rate enters the balance of a single soluble factor. It is nevertheless the parameter that determines, for the constitutive laws and baseline values considered here, the interval of coexistence of the two stable positive equilibria. The comparison of killing rates in Section 5.3 indicates where the kinetic description may make a difference. Activities that account for the response at high tumour density need not account for it at low density. Understanding how this difference affects the transition between control and escape requires following the evolution of the activity distributions themselves.

## Appendix A. Positive equilibria and their stability

We prove Proposition 4.2. In this appendix we write *λ* = *λ*_1_, *p* = *δ*_1_ and *q* = *δ*_2_. In particular, *q* = 0.03 throughout the equilibrium count. We treat the fixed numerical entries of Table 1 as exact rational numbers.

### A.1. Counting positive equilibria

Set *D* = *p*(1 − *s*)*d*(*s*) and *N* = *λsd*(*s*) − *qσ*(1 − *s*), so that *X* = *N/D* in (4.12). Clearing denominators in (4.13) gives the polynomial

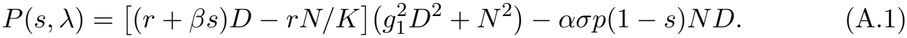

Indeed, 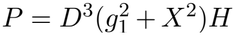 on 0 *< s <* 1. The degree in *s* is seven, with leading coefficient 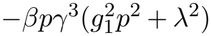. Since *P* (0, *λ*) *>* 0 *> P* (1, *λ*) for *λ >* 0, the number of roots in (0, 1) can change only at a multiple root.

For clarity, we give the rational sign computations used to locate all such changes. For a polynomial *Q* of degree *k*, let *V*_*Q*_(*a, b*) denote the number of sign changes in the coefficients, in ascending order and omitting zeros, of

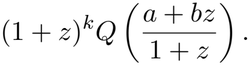

For *b* = ∞ we use *Q*(*a* + *z*). By Descartes’ rule of signs, a variation of zero or one gives the exact number of roots in (*a, b*) counted with multiplicity.

Let *R*(*λ*) = *λ*^−6^ disc_*s*_ *P*. Substitution of the parameters in (A.1) gives a polynomial *R* of degree 15. The following sign counts use rational arithmetic. None of the finite endpoints is a zero of the polynomial being tested.

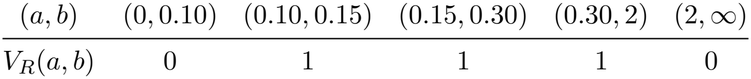

For *P* (·, *λ*) we obtain

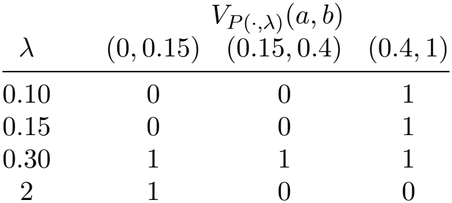

These computations can be reproduced directly from (A.1). The discriminant equals − Res_*s*_(*P*, ∂_*s*_*P*)*/* lc_*s*_(*P*), where lc_*s*_ denotes the leading coefficient in *s*. For 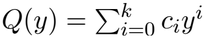, the coefficients to be tested on a finite interval are those of ∑_*i*_*c*_*i*_(*a* + *bz*)^*i*^(1 + *z*)^*k*−*i*^. Substitution of the endpoints in Proposition 4.2 gives opposite signs of *R* in each of the two indicated brackets.

It follows that the discriminant has precisely three simple positive zeros. At a simple zero of the discriminant, the polynomial has just one double root and all its other roots are simple. To see this, the nullity of the Sylvester matrix of *P* and ∂_*s*_*P* equals the degree of their greatest common divisor. Nullity at least two would force the determinant and its first derivative to vanish. The double root is real since the coefficients are real.

At a double root in (0, 1), *H*_*ss*_ ≠ 0 because the factor multiplying *H* in *P* is positive. We also have *H*_*λ*_ *<* 0. Indeed, if

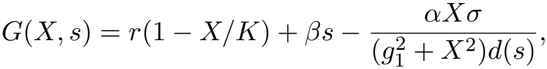

then *H* = *G*(*X*(*s, λ*), *s*). At a root in (0, 1) we have *X >* 0, whence *G*_*s*_ *>* 0, *X*_*s*_ *>* 0 and *X*_*λ*_ *>* 0. Thus *H*_*s*_ = 0 implies *G*_*X*_ *<* 0 and *H*_*λ*_ = *G*_*X*_*X*_*λ*_ *<* 0. The implicit function theorem now gives *λ* as a function of *s* with *λ*^′^ = 0 and *λ*^′′^ = −*H*_*ss*_*/H*_*λ*_ ≠ 0. Thus the number of roots changes by two. The first discriminant zero, in (0.10, 0.15), therefore corresponds to a double root outside (0, 1). The other two give the changes from one to three and from three to one. Since *H*_*λ*_ *<* 0 at the two folds, and *H* is positive at *s* = 0 and negative near *s* = 1, the first change occurs at a local minimum of *H* and the second at a local maximum. This also identifies the branches that meet at each fold.

### A.2. The linearisation and the saddle-node conditions

Write *U* = (*X, T, φ*) and denote the vector field in (4.7) by *F*. At a positive equilibrium put

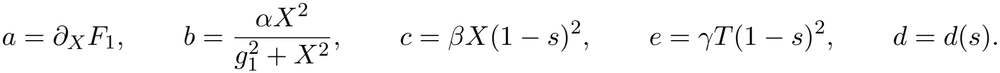

The Jacobian and its characteristic polynomial are

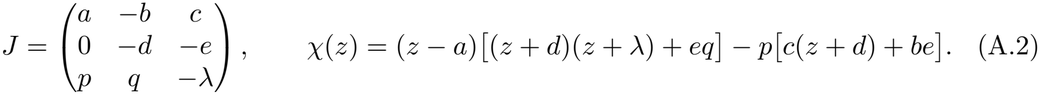

Put *S* = *d* + *λ* and *M* = *dλ* + *eq*. Differentiating (4.12) gives *X*_*s*_ = *M/*[*pd*(1 − *s*)^2^]. Since *F*_1_ = *XH* along the parametrisation and *H* = 0 at equilibrium, differentiation at fixed *λ* gives *XH*_*s*_ = *aX*_*s*_ − *bT*_*s*_ + *c/*(1 − *s*)^2^, where *T*_*s*_ = −*γT/d*. Hence

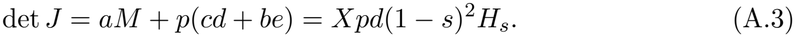

Thus the sign of *H*_*s*_ determines the sign of the determinant.

If det *J >* 0, then *χ*(0) *<* 0. When *a >* 0 we also have *χ*(*a*) = −*p*[*c*(*a* + *d*) + *be*] *<* 0. In either case *χ* has a real root *z*_+_ *>* max{0, *a*}. The other two roots have positive product and sum *a* − *S* − *z*_+_ *<* 0, so both have negative real parts.

Suppose now that det *J* ≤ 0. Then *A* = −*a >* 0. At equilibrium *pX* + *qT* = *λs/*(1 − *s*), and the baseline values satisfy *β* ≤ *γ*. Consequently

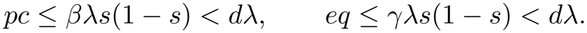

In particular *M > pc* and *S*^2^ *> M*. Writing *χ*(*z*) = *z*^3^ + *a*_1_*z*^2^ + *a*_2_*z* + *a*_3_ gives

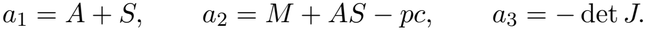

The first two coefficients are positive and

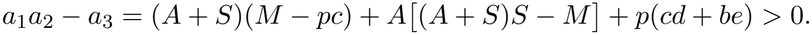

For det *J <* 0 the Routh–Hurwitz criterion gives local asymptotic stability. For det *J* = 0 there is a simple zero eigenvalue and both remaining eigenvalues have negative real parts. At simple roots the signs of *H*_*s*_ alternate, starting with a negative sign. Since *X*_*s*_ *>* 0, this gives the stated stability in order of increasing tumour density.

Finally, along *U* (*s, λ*) = (*X*(*s, λ*), *T* (*s*), *s/*(1 − *s*)) one has

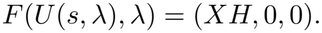

At either double root, *U*_*s*_ spans ker *J*. If *w* is a nonzero left nullvector, then *w*_1_ ≠ 0 because the lower right block of *J* has determinant *M >* 0. Differentiating the identity once in *λ* and twice in *s* and multiplying by *w*^⊤^ gives

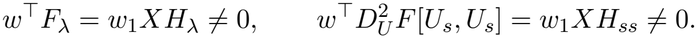

These are the transversality and quadratic nondegeneracy conditions for a saddle-node bifurcation. This completes the proof of Proposition 4.2.

## Code availability

The MATLAB and Python scripts and numerical records for Figures 3–6 are available at https://github.com/renee29/TFGBeta-KTAP-Simulations-07-2026. Version 1.0.1 of the software is archived on Zenodo under the MIT licence [26].

## Acknowledgements

This work was partially supported by the María Zambrano Senior grant funded by the Spanish Ministerio de Universidades and Next-Generation EU (R.F.), and by Grant C-EXP-265-UGR23 funded by the Consejería de Universidad, Investigación e Innovación and the ERDF/EU Andalucía Programme. The authors acknowledge support from Grant PID2022-137228OB-I00 funded by the Spanish Ministerio de Ciencia, Innovación y Universidades (MICIU/AEI/10.13039/501100011033) and the ERDF/EU, and from the Modeling Nature (MNat) Research Unit (project QUAL21-011).

